# Freezing-Point: An adaptive open-source software for automated quantification of freezing behavior

**DOI:** 10.64898/2026.12.02.770489

**Authors:** A. Guglietti, J. Bonnet Da Silva, S. Pietropaolo, B. Bontempi, G. Courtand

**Author notes:** Co-last authors (B. Bontempi, G. Courtand).

## Abstract

Fear conditioning in rodents is a widely used paradigm for investigating associative learning and memory, in which freezing behavior serves as a quantitative measure of conditioned fear memory. Although numerous automated approaches are available, accurate and reproducible freezing quantification remains challenging because existing workflows often require user-dependent threshold selection, extensive parameterization, or specialized computational expertise. Consequently, many researchers continue to rely on manual scoring. Here, we introduce Freezing-Point, an open-source software package for automated freezing quantification that implements an adaptive, data-driven threshold estimation algorithm to objectively derive detection thresholds directly from activity time series while maintaining user oversight throughout the analytical workflow. Freezing-Point supports both pixel-based video analysis and pose-estimation workflows, integrating raw video with outputs from tools such as DeepLabCut and SLEAP. Its user-centered graphical interface provides access to raw data, processing steps, and analysis results, allowing users to inspect, validate, and refine automated quantification. Validation across standard fear-conditioning paradigms demonstrates robust performance across diverse video qualities and experimental conditions, with accuracy comparable to manual scoring. By combining adaptive analysis, transparency, accessibility, and flexibility, Freezing-Point provides a reproducible framework for standardized freezing quantification across experimental setups, facilitating more reliable comparison and reproducibility of fear-conditioning studies.

## Introduction

Fear conditioning is an established behavioral paradigm used in memory research to study associative learning^1^. It involves pairing a neutral stimulus (conditioned stimulus, e.g., a context or a sound) with an aversive experience (unconditioned stimulus, e.g., a foot shock), leading to the formation of a persistent memory trace, also referred to as a memory engram. This learned association is commonly expressed as freezing behavior, defined as the absence of all voluntary movements except those required for respiration. Because it generates rapid, robust, and durable memories, fear conditioning in rodents provides a widely used animal model for investigating the major stages of associative memory, including encoding, consolidation, and retrieval processes. The duration of freezing is widely used as a quantitative measure of conditioned fear memory ^2,3^ and is typically quantified from video recordings using manual scoring approaches, often assisted by event-logging tools (BORIS^4^, The Observer Noldus^5^) or stopwatch-based annotation methods.

While human scoring remains widely used, it is time-consuming and subject to inter- and intra-rater variability, which may be further exacerbated by natural variability in behavioral expression across animals and differences in behavioral interpretation among experimenters^6,7^.

Over the past two decades, advances in digital video acquisition and computer vision have transformed behavioral neuroscience, making automated analysis an increasingly attractive alternative to manual scoring. Compared with earlier approaches based on photobeam interruption or force transducers, video-based methods provide a flexible, non-invasive and accurate means of quantifying freezing behavior^8^. Consequently, numerous software solutions have been developed for automated freezing detection^9^, including both commercial (e.g. EthoVision–Noldus^10^, ANY-maze^11^) and freely available open-source alternatives such as Phobos^12^, ScaredyRat^13^, BehaviorDepot^14^, and EZTrack^15,16^. Together, these tools have considerably expanded the possibilities for automated behavioral quantification. More recently, advances in markerless pose estimation have further broadened the field. For instance, tools such as DeepLabCut ^17^ and SLEAP^18^ enable accurate extraction of animal posture and movement from video recordings, providing rich behavioral information that can be integrated into downstream analysis pipelines (MARS^19^, A-SOID^20^, B-SOID^21^, SimBA^22^, Vame^23^, DLC2Action^24^) for freezing quantification and other behavioral analyses.

Despite these technological advances, selecting an appropriate freezing analysis workflow remains challenging. We performed a systematic review of 131 open-access publications published between 2020 and 2025 which revealed that, among studies clearly reporting their freezing analysis method, more than 20% still relied on manual scoring, whereas only 12% used open-source software (**Supplementary Table 1**). These observations suggest that, despite the availability of numerous automated solutions, barriers related to accessibility, usability, and workflow complexity continue to limit their widespread adoption across research laboratories^25^.

Several factors may contribute to these barriers. Existing tools differ considerably in their analytical workflows, implementation requirements, user interfaces, computational environments, and analytical flexibility. Researchers must often choose between different platforms (e.g., MATLAB, Python, ImageJ, or Napari), analytical strategies (video- or pose-based), and installation procedures, each with its own documentation, dependencies, and learning curve. Consequently, selecting and implementing an appropriate workflow may represent a substantial practical challenge, particularly for laboratories with limited computational expertise.

Beyond software accessibility and implementation, existing automated approaches also differ substantially in their analytical workflows. Some tools rely on predefined parameters to quantify animal activity from video or tracking data before applying user-defined thresholds to detect freezing episodes (EZ_track, BehaviorDepot, Ethovision,). Others use supervised statistical or machine-learning approaches that require representative behavioral examples for classifier training (Phobos). Although both strategies have proven effective, they typically require user-dependent decisions during parameter selection, threshold definition, or training, potentially affecting reproducibility across users, datasets, and experimental conditions. These limitations highlight the need for automated approaches that minimize user-dependent decisions while adapting objectively to the characteristics of individual datasets without compromising transparency or user oversight.

To address these challenges, we developed Freezing-Point, an open-source software package designed to facilitate automated freezing quantification through a robust, data-driven analytical framework. Freezing-Point implements an adaptive threshold estimation algorithm that automatically derives detection thresholds directly from activity time series while maintaining full user oversight through an interactive graphical interface. The software supports both video-based and pose-estimation-based analyses and is distributed as a standalone application for Windows and Linux, as well as a Python package for advanced users. Here, we describe the design and implementation of Freezing-Point and evaluate its performance against manual scoring during memory encoding and retrieval of both recent and remote contextual fear memories, encompassing a range of freezing profiles. We further assess its robustness under different video acquisition conditions, identifying illumination and image contrast as the principal determinants of automated freezing detection accuracy.

## Results

### Design principles and analytical workflow of Freezing-Point

Freezing-Point was developed around three complementary design principles intended to improve the usability, reproducibility, and transparency of automated freezing analysis. First, preprocessing should modify the original data as little as possible, limiting corrections to those required to remove technical artefacts while preserving behavioral information. Second, analytical decisions should be automated whenever possible to minimize user-dependent variability and improve reproducibility. Third, users should remain closely connected to their data throughout the analytical process through continuous visual feedback and opportunities for interactive validation. These principles guided both the software architecture and the analytical workflow implemented in Freezing-Point (**Figure 1**).

**Figure 1:**
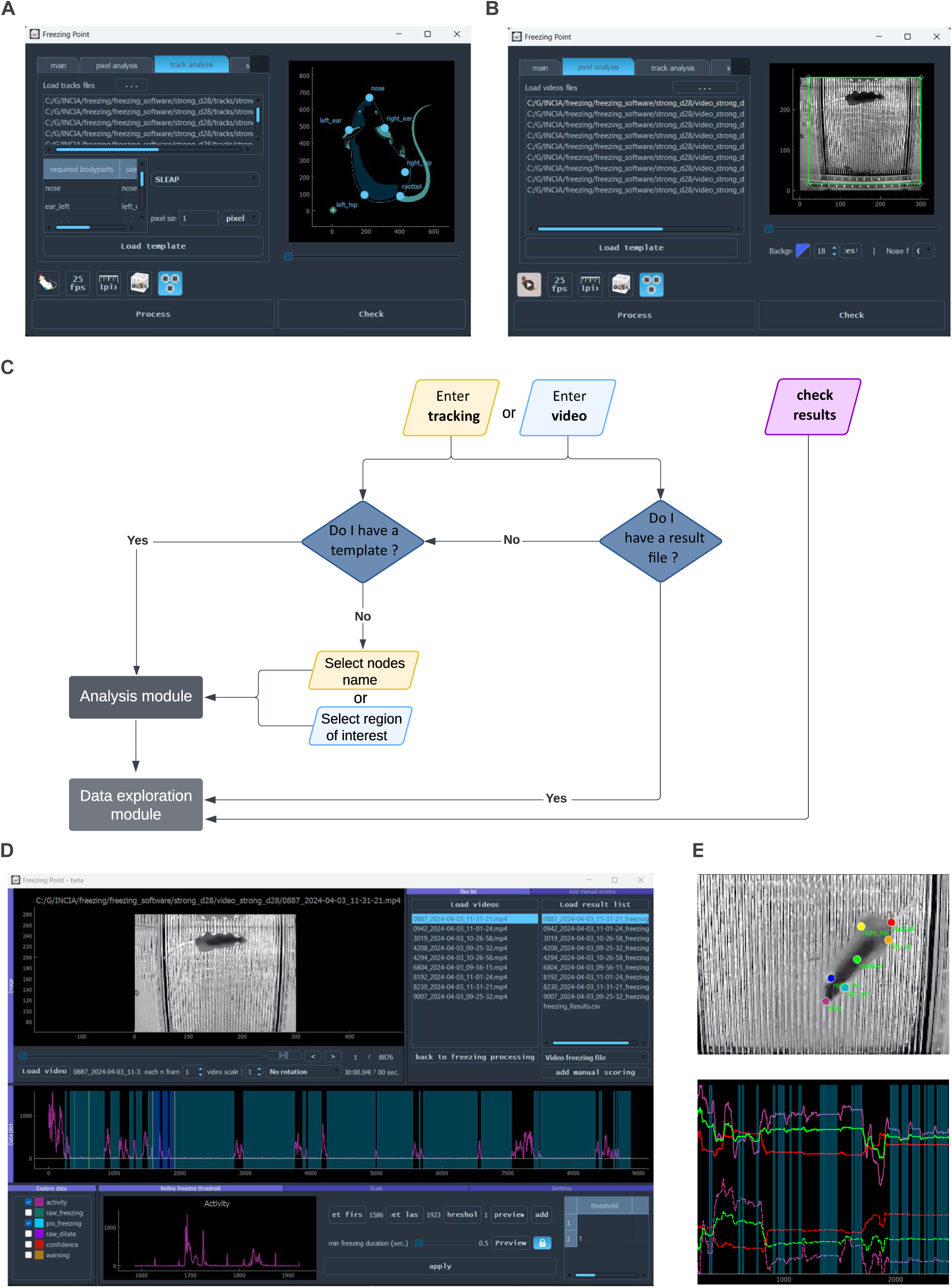
Freezing-Point general functionnal diagram. (A) Track based analysis panel: Interface allowing correspondence to be established between the labels used in the software and those defined by the user. (B) Pixel based analysis panel (Interactive icons allow the user to check and modify analysis parameters). (C) functionnal block diagram. (D) Main visualisation and user refinement interface. (E) video and signal plot synchronization.

To accommodate different experimental workflows, Freezing-Point supports two complementary analysis pipelines depending on the available input data: direct analysis of raw video recordings (**Figure 1B: pixel-based analysis**) or analysis of pose-estimation outputs generated by markerless tracking software such as DeepLabCut or SLEAP (**Figure 1A: tracking-based analysis**). Although the two pipelines rely on different sources of behavioral information, they share a common analytical framework for freezing detection and generate comparable quantitative outputs (**Figure 1C**). The pixel-based pipeline estimates animal activity from frame-to-frame changes in pixel intensity following image pre-processing, whereas the tracking-based pipeline computes activity from the displacement of tracked anatomical landmarks. In both cases, activity is converted into a one-dimensional time series that is subsequently processed using the same adaptive threshold estimation algorithm to identify freezing episodes. The software outputs quantitative measures including freezing duration, freezing bout number, frame-by-frame activity traces, and summary tables that can be readily exported for subsequent statistical analyses (**Figure 1D**).

To combine automation with analytical transparency, Freezing-Point provides two complementary operating modes. In fully automated mode, freezing detection is performed with minimal user intervention, enabling rapid batch analysis of large datasets. Alternatively, an interactive visualization interface allows users to inspect raw data, intermediate processing steps, and detected freezing episodes alongside the original recordings, providing continuous visual feedback and, when necessary, rapid refinement of detection parameters. This workflow preserves the efficiency of automated analysis while maintaining direct user oversight throughout the analytical process.

### Adaptive threshold estimation: a data-driven algorithm for freezing detection

A central challenge in automated freezing quantification is determining an activity threshold that reliably distinguishes genuine immobility from residual movement. Thresholds that are too permissive may classify subtle movements as freezing, whereas overly stringent thresholds may fail to detect true freezing episodes. Most existing approaches therefore rely on user-defined thresholds or supervised training procedures, making analyses dependent on operator choices and experimental conditions. To overcome these limitations, Freezing-Point implements a fully automated, data-driven algorithm that estimates freezing detection thresholds directly from the activity time series generated for each recording. Inspired by concepts from greedy optimization and watershed segmentation, the algorithm identifies periods of minimal activity and automatically derives a threshold representative of the intrinsic motion characteristics of each dataset (**Figure 5A**). Consequently, threshold estimation adapts automatically to differences in recording conditions without requiring manual parameter optimization.

The same threshold estimation strategy is applied to both analytical pipelines. Although activity originates either from frame-to-frame pixel intensity changes or from the displacement of tracked anatomical landmarks, freezing detection relies on an identical decision framework, ensuring methodological consistency while remaining adaptable to different experimental configurations. This common analytical framework enables direct comparison between pixel-based and tracking-based analyses while preserving the specific advantages of each input modality. Importantly, automated threshold estimation is complemented by continuous visual inspection through the graphical interface. Users can directly compare detected freezing episodes with the original recordings and, when necessary, rapidly adjust detection parameters before final validation ( **Figure 6**). This combination of automated analysis and user supervision minimizes subjective intervention while preserving transparency and flexibility.

### Freezing-Point accurately quantifies conditioned freezing

We first evaluated the ability of Freezing-Point to quantify freezing behavior during a standard contextual fear-conditioning paradigm. Adult C57BL/6J mice underwent contextual fear conditioning training and recent memory was assessed 24 h later by re-exposure to the conditioning context (**Figure 2**). A non-shocked group served as controls. Freezing behavior was quantified independently by two experienced observers and by the pixel- and tracking-based implementations of Freezing-Point. Conditioning and retrieval sessions provide complementary validation conditions, as freezing progressively develops during training following shock delivery, whereas retrieval reflects the expression of an established fear memory. Freezing quantification across both phases therefore assessed the ability of the software to capture both dynamic changes in freezing and sustained periods of conditioned immobility.

**Figure 2:**
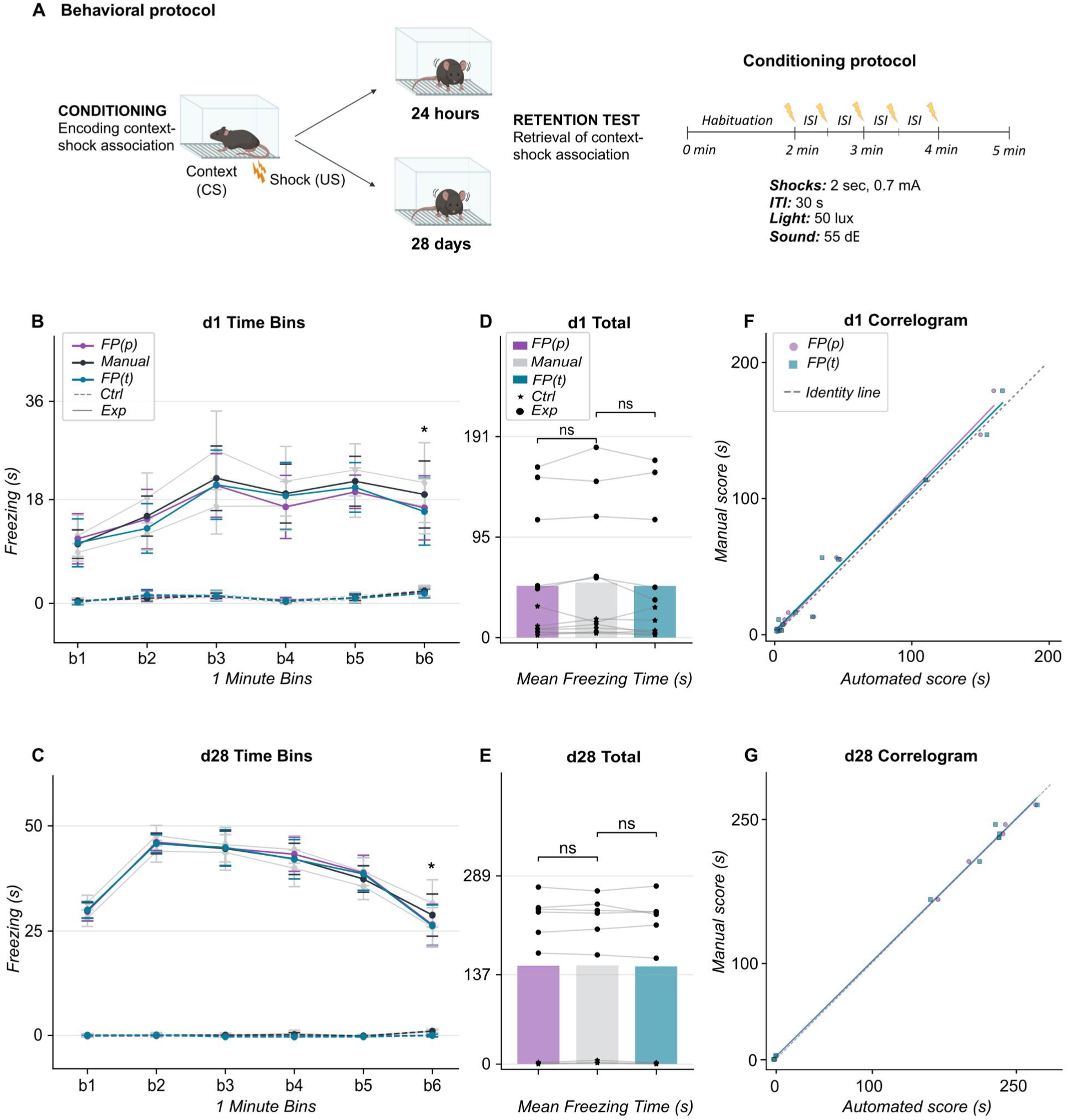
Comparison of freezing time measurement methods for protocol validation.**(A)** Animals in both groups were exposed to the same conditioning protocol, followed by retention intervals, either 24 h or 28 days. **(B,C)** Measurement of freezing time divided in one minute time bins, performed manually (we consider the mean of two scorers) and using the two methods proposed by FreezingPoint, either from videos via pixel-based automatic analysis (FP(p)) or from tracking files (FP(t)) at day one post-conditionning and at 28 days post-conditionning. **(D,E)** Total freezing scores across animals at day one and at 28 days evaluated using 3 different methods (FP(p), manual, FP(t)), (ns) p>0.05. **(F)** Comparative correlation analysis between software-based (FreezingPoint method p and t) and manual measurements.

Manual video scoring by two experienced human observers revealed the expected increase in freezing behavior in conditioned animals compared with non-shocked controls during both the conditioning and retrieval sessions (**Figure 2**). Both analytical pipelines accurately reproduced these behavioral differences, detecting significantly higher freezing levels in conditioned animals while preserving the temporal dynamics of freezing throughout the experiments. During conditioning, freezing remained minimal before foot-shock delivery and increased markedly after each shock, demonstrating successful acquisition of the conditioned association. During the retrieval test, robust freezing was observed selectively in conditioned animals, whereas control animals displayed very low levels of immobility. Comparable results obtained with the pixel-based and tracking-based analyses demonstrate that both approaches reliably quantify conditioned fear expression under standard experimental conditions.

To further evaluate agreement at the individual-animal level, automated freezing estimates were compared with manual scoring using Pearson correlation analyses. Both analytical pipelines showed strong correlations with manual measurements (Pearson’s *r* > 0.95), indicating excellent agreement across animals and experimental sessions (**Figure 2F,2G**).

Because correlation alone does not assess measurement agreement (two methods may be strongly correlated while differing systematically in absolute values^26,27^, we next compared automated bouts classifications with manual annotations using confusion-matrix analyses. Freezing-Point achieved high accuracy, precision, recall, specificity, and F1 scores across experimental conditions (precision >75%; recall > 90%; F1 > 0,80), demonstrating reliable discrimination between freezing and movement at the event level.

Together, these results demonstrate that Freezing-Point accurately quantifies conditioned freezing while faithfully reproducing both overall freezing levels and the temporal dynamics of fear memory expression.

### Agreement with expert manual scoring

To determine how closely Freezing-Point reproduces expert behavioral assessment, automated freezing estimates were compared with the consensus of two experienced human observers, which served as the reference standard. Contextual fear memories are thought to evolve over time, with freezing behavior differing between recent and remote memory tests (**Supplemental figure 4**). This temporal dissociation was leveraged to assess software performance across distinct behavioral profiles characterized by varying levels and duration of freezing occurring during two retrieval sessions administered either 24 hours or 28 days following conditioning. Because strong correlations can mask systematic measurement differences, agreement was evaluated using measures of absolute agreement, including mean absolute error (MAE), systematic bias, intraclass correlation coefficients (ICC), and Bland–Altman analyses. At both retrieval sessions, the pixel- and tracking-based implementations of Freezing-Point showed excellent agreement with manual scoring, with low absolute errors, minimal systematic bias, and near-perfect ICC values (**Table 1**). At 24 h, the human inter-rater comparison itself yielded a bias of −11.84 s, MAE of 14.77 s, and ICC of 0.925 [0.750, 0.980], reflecting the inherent subjectivity of manual scoring. Both Freezing-Point implementations achieved markedly superior agreement with the human reference: the pixel-based implementation yielded a MAE of 6.40 s, and ICC of 0.990 [0.970, 1.000], while the track-based method yielded a MAE of 7.26 s, and ICC of 0.988 [0.960, 1.000]. Similar performance was observed at 28 days, with MAEs of 3.14 s and 4.98 s and ICC values of 1,00 and 0,998 for the pixel- and tracking-based pipelines, respectively (**Table 1**).

**Table 1.** Agreement between automated scoring methods and human manual scoring at d1 and d28. The human inter-rater row serves as the reliability benchmark. All automated methods were compared against the mean of the two human scorers. Bias: mean signed difference (software − reference), in seconds; positive values indicate overestimation. MAE: mean absolute error, reflecting average absolute deviation from the reference irrespective of direction. SD diff: standard deviation of individual differences (Bland–Altman spread). ICC(A,1): intraclass correlation coefficient, two-way mixed-effects model, absolute agreement, single measures, penalizing both random variability and systematic bias. Values ≥ 0.90 indicate excellent reliability. 95% CI: confidence interval of the ICC estimate. All ICCs were statistically significant (p < 0.001).

| **Method** | **Bias (s)** | **MAE (s)** | **SD diff (s)** | **ICC(A,1)** | **95% CI** |
|---|---|---|---|---|---|
| ***Day 1 (n = 12) — Human inter-rater: Bias = −11.84 s \| MAE = 14.77 s \| ICC = 0.925 [0.750, 0.980]*** |  |  |  |  |  |
| FreezingPoint (pixel) | −3.09 | 6.40 | 8.31 | 0.990 | [0.970, 1.000] |
| FreezingPoint (track) | −3.23 | 7.26 | 9.41 | 0.988 | [0.960, 1.000] |
| ***Day 28 (n = 9) — Human inter-rater: Bias = −14.80 s \| MAE = 15.24 s \| ICC = 0.983 [0.850, 1.000]*** |  |  |  |  |  |
| FreezingPoint (pixel) | −0.44 | 3.14 | 3.74 | 1.000 | [1.000, 1.000] |
| FreezingPoint (track) | −1.47 | 4.98 | 6.82 | 0.998 | [0.990, 1.000] |

**Table 2.** Freezing detection performance across video acquisition conditions relative to the mean of two human observers. LD camera: monochrome, low-resolution (300 × 280 pixels, 25 fps). HD camera: high-resolution color sensor (1152 × 852 pixels, 50 fps). HD camera rescaled: HD recordings downsampled to LD spatial resolution and frame rate. HD camera contrast: HD video with contrast enhancement. Pixel: frame subtraction method. Track: SLEAP-based pose estimation. MAE: mean absolute error relative to human mean. Pearson r computed against human mean score. (*)Human inter-rater MAE (Scorer 1 vs. Scorer 2) = 13.4 s.

| **Condition** | **Mean ± SD (s)** | **MAE vs. human (s)** | **Pearson r (vs. human)** |
|---|---|---|---|
| **Human observers** | 61.6 ± 37.4 | 13.4* | — |
| HD camera (pixel) | 64.1 ± 49.4 | 21.1 | 0.83 |
| HD camera rescaled (pixel) | 69.0 ± 51.3 | 19.2 | 0.85 |
| HD camera contrast (pixel) | 75,70 ± 48,6 | 17,85 | 0,90 |
| HD camera (track) | 70.1 ± 33.8 | 18.9 | 0.83 |
| LD camera (pixel) | 69.0 ± 44.2 | 12.4 | 0.95 |
| LD camera (track) | 84.9 ± 48.8 | 24.6 | 0.91 |

While correlation analyses demonstrated strong covariation between automated and manual scores across animals, Bland–Altman analyses revealed minimal systematic over- or under-estimation across the full range of freezing values, with limits of agreement comparable to those observed between human scorers. Importantly, agreement between Freezing-Point and the human consensus was comparable to the variability observed between independent human scorers. Together, these results indicate that Freezing-Point not only reproduces relative differences in freezing behavior across animals but also provides absolute freezing estimates that closely match expert manual scoring.

The two Freezing-Point implementations offer complementary advantages. The pixel-based method is computationally straightforward and requires no network training, making it immediately deployable with minimal configuration. It is, however, susceptible to visual disturbances such as shadows or optical fibers in the field of view. The track-based method is inherently less sensitive to such artefacts, offers faster inference at runtime (excluding the initial network training phase), and integrates naturally into pose estimation pipelines that provide richer postural information beyond simple freezing quantification. In both cases, agreement with human scoring was within the bounds of human inter-observer variability, supporting the validity of both approaches for routine use.

### 2. Robustness of freezing detection across video acquisition conditions

A practical requirement for automated behavioral analysis is robust performance across the wide variety of video acquisition conditions encountered in behavioral neuroscience laboratories. Camera hardware, illumination, image contrast, spatial resolution, and recording quality all influence the visual information available for motion detection and may therefore affect freezing quantification. To evaluate the robustness of Freezing-Point, we analyzed identical retrieval sessions acquired simultaneously using two camera systems with markedly different imaging characteristics (**Figure 3**). The first consisted of a monochrome infrared-sensitive camera providing relatively low spatial resolution but high image contrast (LD camera - 300 × 280 pixels - 25 frames per second), whereas the second was a high-resolution color camera operating under visible illumination (HD camera - 1152 × 852 pixels - 50 frames per second). Human inter-rater agreement for this dataset yielded a MAE of 13.4 s and an ICC of 0.879 [0.56, 0.97], providing a practical benchmark against which automated performance could be evaluated (**Figure 3**). Additional analyses using digitally downsampled videos and local contrast enhancement (CLAHE) were performed to independently assess the contribution of spatial resolution and image contrast to freezing detection accuracy (see Methods).

**Figure 3:**
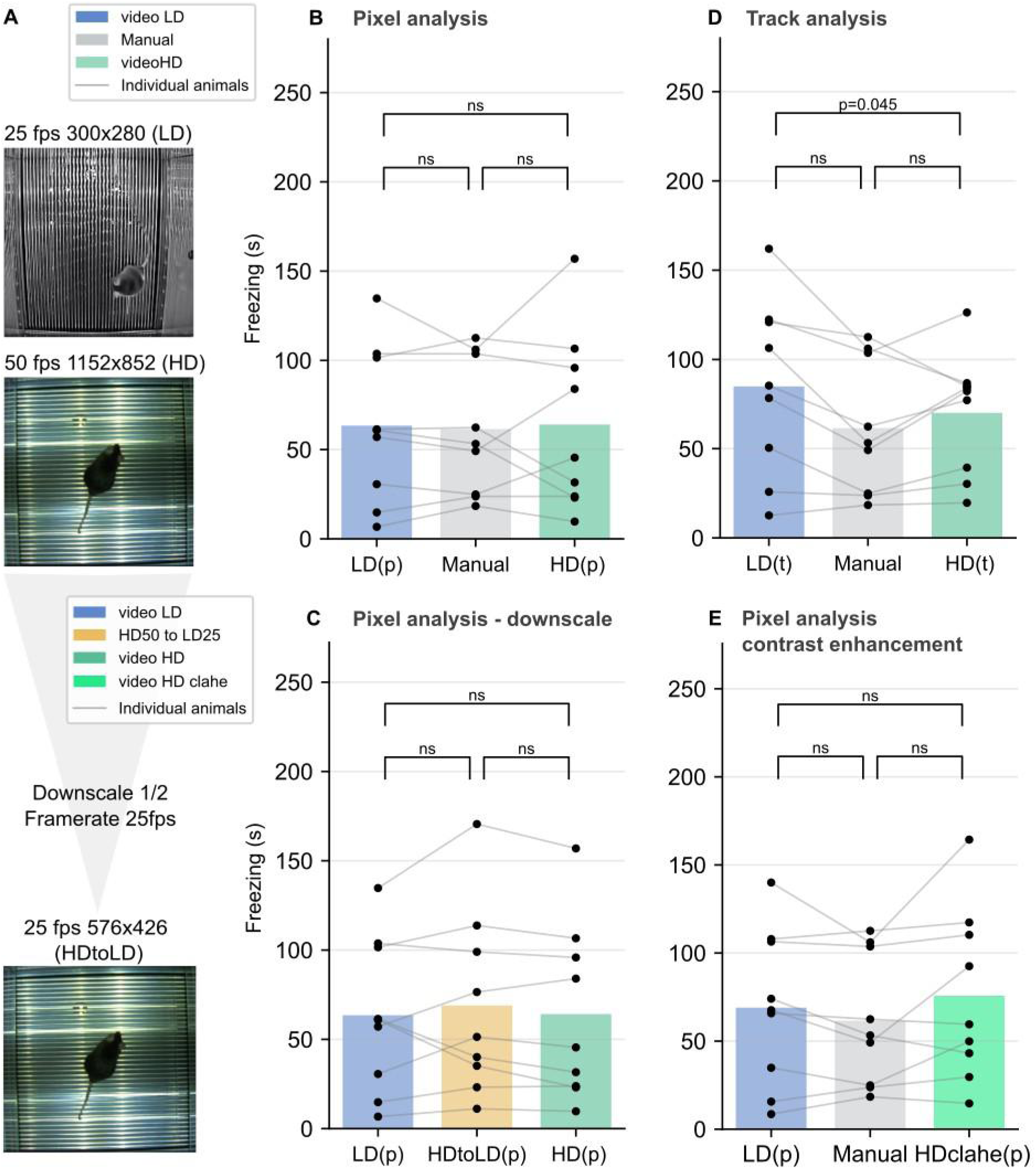
Software robustness to video acquisition variability. A: Freezing detection was performed using both the pixel-based (B,C,E) and track-based methods (D), total freezing values per animal with the mean of two human scorers serving as the reference standard (Human mean ± SD: 61.6 ± 37.4 s). B: video LD = low resolution camera (300x280 pixels), framerate = 25fps; video HD = high resolution camera (1152x852 pixels), framerate = 50fps ; To dissociate the contribution of spatial resolution from that of illumination and contrast, two additional conditions were evaluated: C: HD recordings digitally downsampled to match LD spatial resolution and frame rate (HD rescaled); and E: HD recordings processed with Contrast-Limited Adaptive Histogram Equalization (CLAHE), a local contrast enhancement algorithm.

We found that agreement between automated quantification and manual scoring remained high under both acquisition conditions but differed according to image quality. Pixel-based analysis showed the highest agreement with human scoring when videos were acquired under infrared illumination with high image contrast (MAE = 12,4 s ; ICC = 0,95), values comparable to normal human inter-rater variability. By contrast, recordings acquired under visible illumination exhibited larger deviations (MAE = 21,1 s; ICC = 0,83), despite their substantially higher spatial resolution (**Figure 3B**). These observations indicate that image contrast contributes more strongly to freezing detection accuracy than spatial resolution alone.

Consistent with this interpretation, reducing the spatial resolution of high-definition recordings had little effect on agreement with manual scoring (MAE = 19.2 s vs. 21.1 s for the original HD; Wilcoxon W = 15, p = 0.43, Cohen’s d = 0.26), indicating that image resolution itself is not the principal determinant of software performance (**Figure 3C**). By contrast, local contrast enhancement produced modest improvements in a subset of recordings (MAE = 17.9 s, ICC = 0.903; Wilcoxon W = 21, p = 0.91 vs. original HD), although the magnitude of this effect varied considerably between animals (**Figure 3E**). Together, these results identify image contrast and signal quality as the principal technical factors influencing automated freezing detection.

Closer examination of individual recordings further revealed that most discrepancies between automated and manual scoring were concentrated in a limited number of animals displaying behaviorally ambiguous states. These recordings were characterized by prolonged immobility interrupted by subtle movements such as sniffing, postural adjustments, or low-amplitude exploratory behaviors that lie near the operational boundary between freezing and movement. Notably, these same recordings also exhibited the greatest variability between independent human observers, indicating that they represent intrinsically ambiguous behavioral states rather than software-specific failures (**Figure 3**).

Taken together, these findings demonstrate that Freezing-Point remains robust across diverse acquisition conditions while identifying the principal factors that influence automated freezing detection. Rather than spatial resolution, image contrast and the presence of behaviorally ambiguous states constitute the major determinants of quantification accuracy. Importantly, these same conditions also increase variability among human observers, suggesting that the remaining discrepancies reflect intrinsic limitations of behavioral classification rather than shortcomings of the automated algorithm.

### Interactive refinement facilitates analysis of challenging datasets

The adaptive threshold estimation implemented in Freezing-Point successfully quantified freezing behavior across the large majority of recordings without user intervention. Nevertheless, because certain recordings may contain atypical behavioral patterns or acquisition artefacts, the software provides an interactive refinement interface that allows users to inspect detected freezing episodes directly alongside the original recordings.

When necessary, detection thresholds can be rapidly adjusted from visually identified freezing sequences and applied either to individual animals or to entire experimental batches (**Figure 4,6**). This functionality enables efficient correction of atypical datasets while preserving the transparency of the analytical workflow and minimizing manual intervention. Rather than replacing automated analysis, interactive refinement complements it by allowing users to resolve the rare cases in which behavioral ambiguity or recording quality challenges fully automated detection.

**Figure 4:**
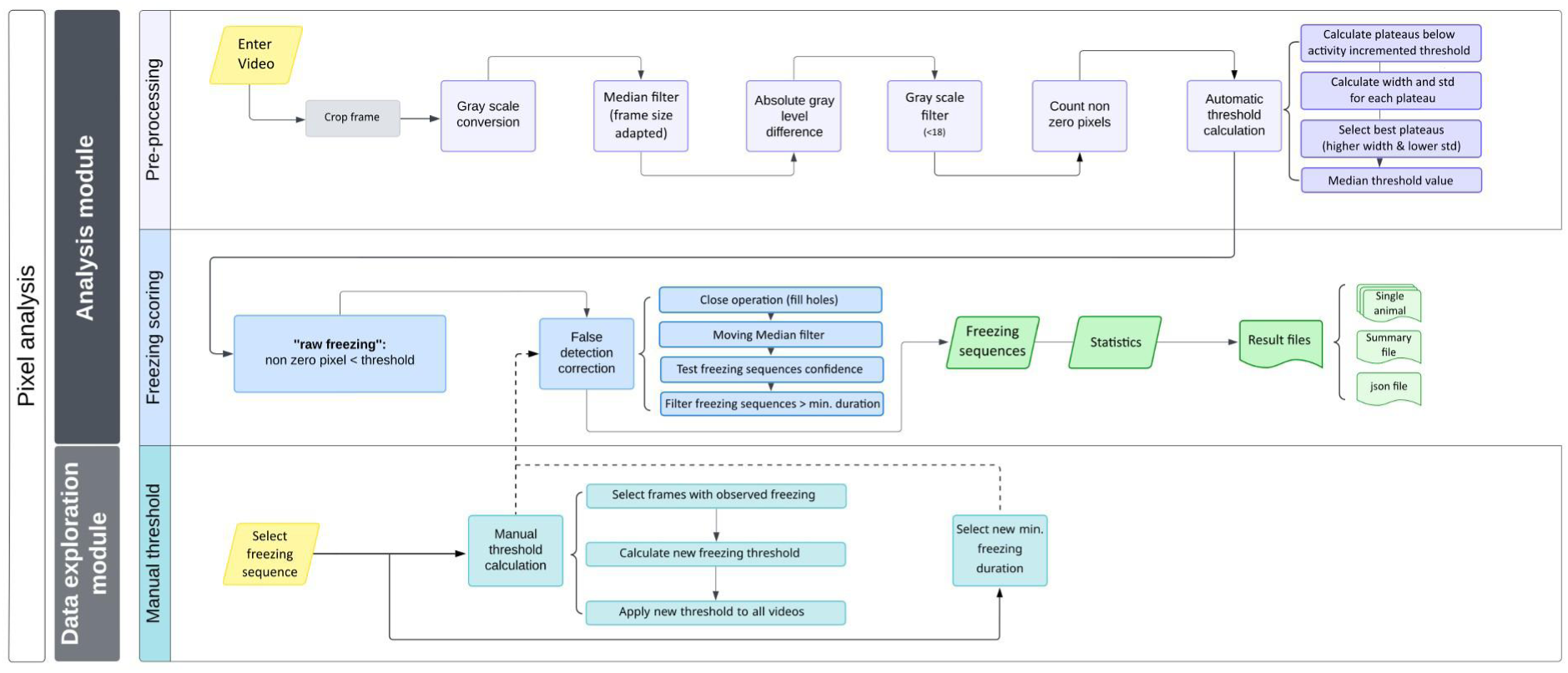
Overview of the pixel analysis pipeline.

**Figure 5.**
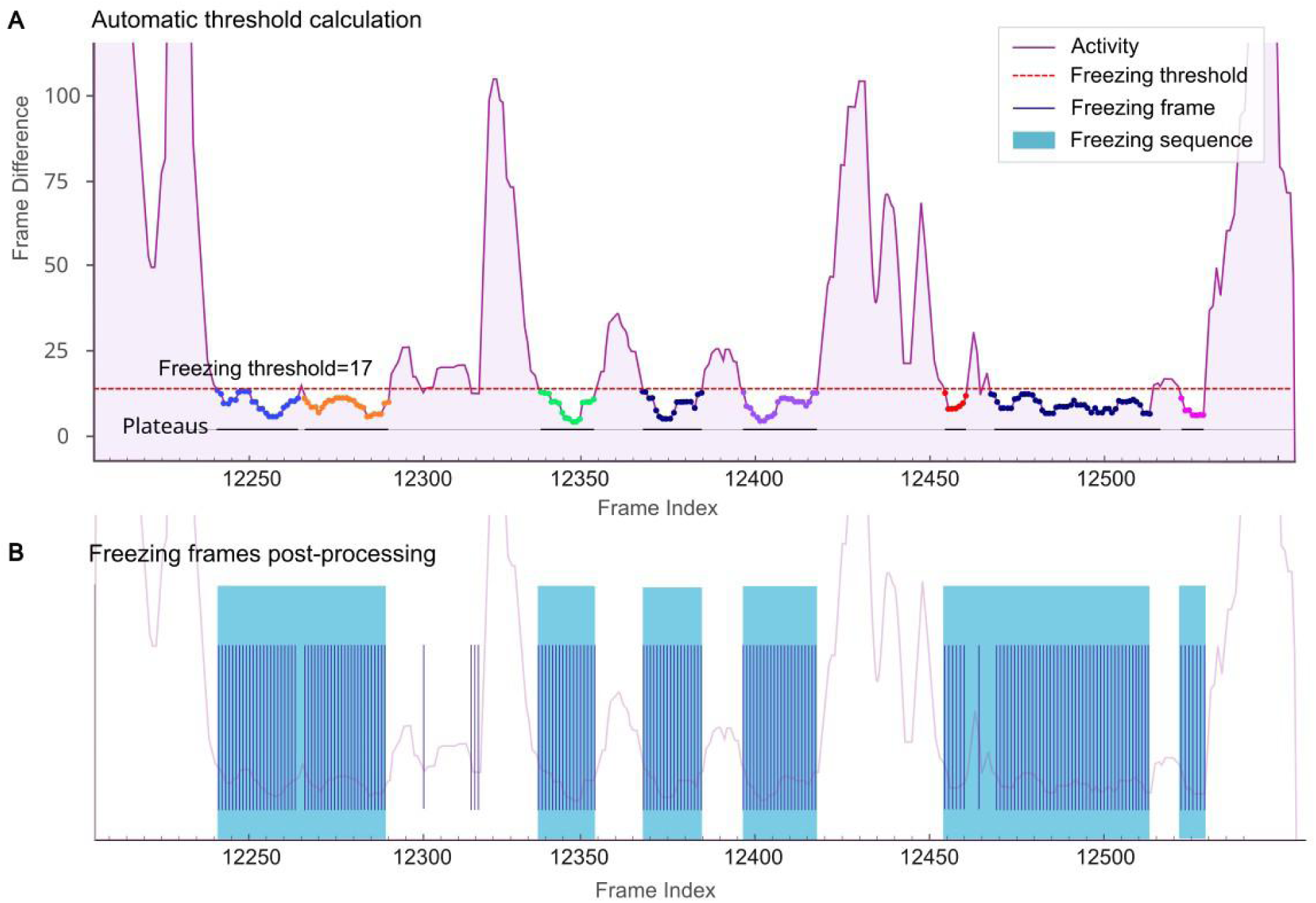
A: Activity threshold search algorithm used to define freezing sequences. In colors different detected plateaus. **B:** Identifying freezing sequences: Before post processing (raw-freezing, dark blue) and selected sequences (light blue) after post processing

**Figure 6.**
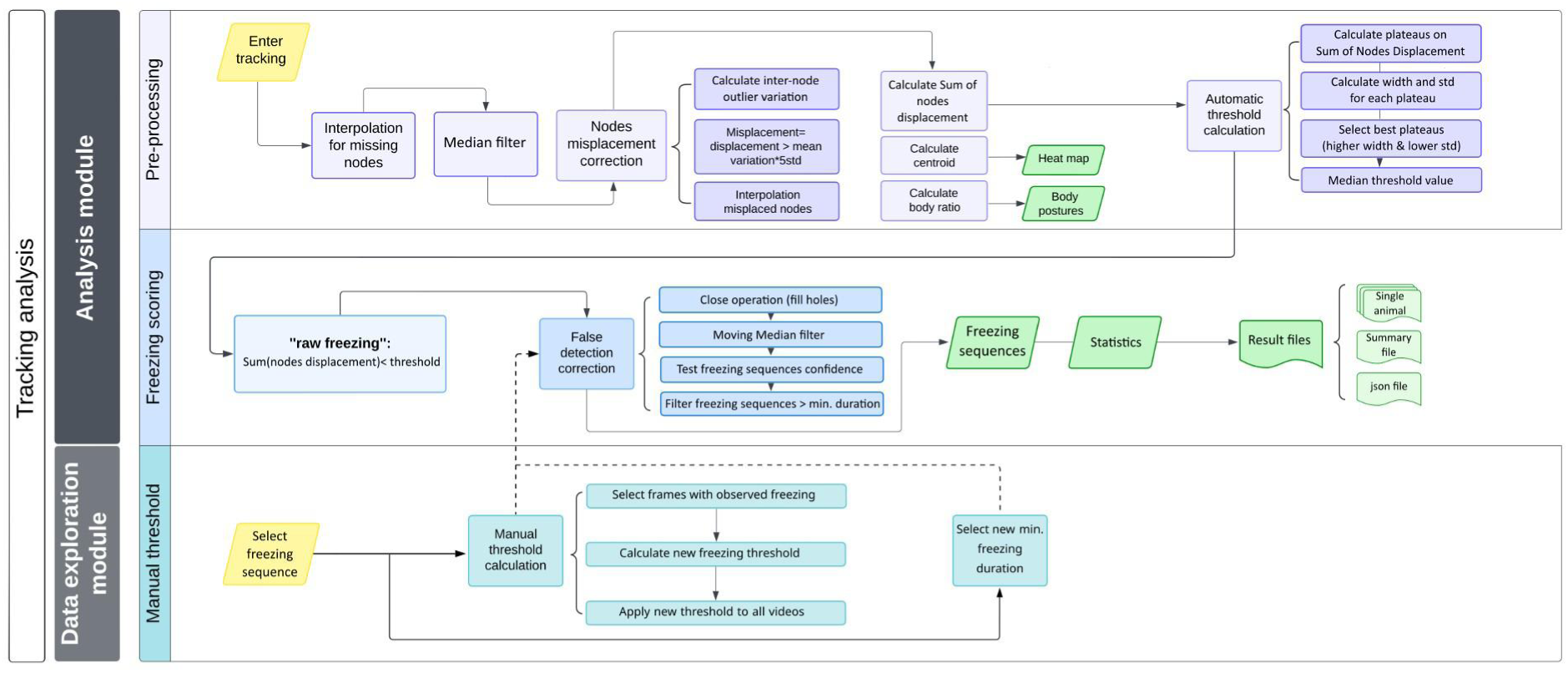
Overview of the tracks analysis pipeline.

## Discussion

The present study introduces Freezing-Point, an adaptive open-source software for automated quantification of freezing behavior that combines a data-driven threshold estimation algorithm with an intuitive and transparent analysis workflow. Freezing-Point accurately quantified freezing across standard contextual fear-conditioning experiments using either pixel-based video analysis or pose-estimation data, showing excellent agreement with manual scoring. Beyond its analytical performance, the software was designed to simplify the analysis workflow while preserving user oversight through continuous visualization and interactive validation. Together, these features provide a robust, accessible and reproducible solution for freezing quantification in behavioral neuroscience.

A major contribution of Freezing-Point lies in its adaptive approach to freezing detection. Most existing workflows require users to define one or several analysis parameters before processing the data, such as activity thresholds, filtering parameters or representative behavioral sequences for classifier training. Although these approaches can perform well, they often require iterative optimization and may introduce operator-dependent variability between experiments or laboratories. In contrast, Freezing-Point estimates the freezing threshold directly from the activity distribution of each dataset, substantially reducing subjective parameter selection while preserving the possibility of visual inspection and manual refinement when required. We believe this combination of automation and user supervision provides an effective balance between reproducibility, flexibility and analytical transparency, particularly when experimental conditions differ across laboratories.

Our validation demonstrates that both the pixel-based and tracking-based pipelines provide freezing estimates that closely match manual scoring across standard fear-conditioning experiments. Importantly, these two approaches should not be viewed as competing methods but rather as complementary analytical strategies. Pixel-based analysis provides a simple and efficient solution requiring only conventional video recordings, whereas the tracking-based pipeline naturally integrates with modern pose-estimation workflows and remains advantageous in experimental situations where video-based motion detection is complicated by optical fibers, miniscopes or other devices attached to the animal. The possibility of analyzing either raw videos or pose-estimation outputs therefore considerably broadens the applicability of Freezing-Point across diverse experimental settings.

### Behavioral ambiguity as the primary source of inter-method variability

Importantly, our results suggest that the largest source of variability in freezing quantification does not necessarily originate from the detection algorithm itself but from the biological complexity of the behavior being measured. Freezing is not a purely binary phenomenon and is frequently interspersed with subtle exploratory or postural movements, such as sniffing, grooming, licking or brief postural adjustments that challenge both automated systems and experienced observers^5,6,23^. The observation that these same animals also generated the greatest disagreement between independent human scorers indicates that a substantial proportion of the observed variability reflects an intrinsic ambiguity in behavioral classification rather than methodological error. From this perspective, automated analysis should not be viewed as replacing human expertise, but rather as providing a standardized and reproducible framework within which such ambiguous cases can be readily identified, reviewed and documented. Equally important, these findings emphasize that manual scoring itself should not be considered an absolute ground truth but rather the best available reference, whose reliability also depends on behavioral complexity and recording quality.

Rather than attempting to eliminate this uncertainty entirely, Freezing-Point was designed to identify and manage these difficult situations. Instead of requiring extensive parameter optimization before analysis or relying exclusively on fully automated decisions, the software combines adaptive threshold estimation with rapid visual verification of the results. This workflow allows users to inspect automatically detected freezing episodes, identify atypical recordings or ambiguous behavioral sequences, and refine the analysis only when necessary. Rather than reducing reproducibility, this transparent validation process enables users to understand how individual decisions influence the final outcome while minimizing unnecessary manual intervention. We believe this approach provides an effective compromise between full automation and expert supervision, improving both analytical transparency and confidence in the final measurements.

Our robustness analyses also provide practical guidance for experimental design. Under our recording conditions, image contrast appeared to influence pixel-based detection more strongly than spatial resolution, emphasizing the importance of appropriate illumination and image quality during acquisition. For tracking-based analyses, performance depended primarily on the quality of the underlying pose-estimation model, highlighting the importance of representative training datasets and accurate keypoint localization. These observations illustrate that reliable automated behavioral analysis depends not only on the detection algorithm itself but also on the quality of the experimental data. By supporting both analytical pipelines and providing continuous visual feedback throughout the analysis, Freezing-Point enables users to rapidly identify acquisition or tracking issues before finalizing quantitative measurements.

Several limitations of the present study should be acknowledged. First, the software was validated in mice using contextual fear conditioning paradigms and a limited number of acquisition configurations. Although the underlying methodology is expected to generalize to other experimental settings, additional validation will be required across other behavioral paradigms, recording conditions and species, including rats. Likewise, while adaptive threshold estimation substantially reduces operator intervention, particularly challenging behavioral sequences may still benefit from manual verification, an option deliberately retained within the software to preserve analytical transparency rather than enforcing fully automated decisions.

In conclusion, Freezing-Point provides an adaptive, transparent and open-source framework for automated freezing quantification that combines robust analytical performance with ease of use. By integrating adaptive threshold estimation, compatibility with both video- and tracking-based analyses, and interactive result validation, the software lowers technical barriers to automated behavioral analysis while promoting reproducibility across laboratories. Beyond fear conditioning, the methodological principles implemented in Freezing-Point may facilitate the development of automated analysis workflows for other behavioral paradigms relying on movement quantification. As an open-source project, Freezing-Point also provides a flexible foundation for future methodological developments driven by the behavioral neuroscience community.

## Material and Methods

### Animals

All animals were male C57Bl6/J adult mice (12-16 weeks), purchased from Janvier (Le Genest St Isle, France) and housed in the animal facility at the INCIA (Bordeaux University). Upon arrival, mice were group-housed in polycarbonate standard cages (33x15x14 cm in size; Tecniplast, Limonest, France), provided with litter (SAFE, Augy, France) and a stainless steel wired lid, and enriched with nesting material. Food (SAFE, Augy, France) and water were provided ad libitum. The animals were maintained in a temperature (22°C) and humidity (55%) controlled vivarium, under a 12:12 hr light–dark cycle (lights on at 7 a.m.).

### Ethical authorizations

All animal procedures were in accordance with the guidelines of the European Communities Directive 86/609/EEC. The animal study protocol was approved by the Institutional Ethics Committee (“Comité d’Ethique pour l’experimentation animale de Bordeaux”, CE 50) and the French Ministry, under the authorization give to S. Pietropaolo (#24078-2019110515451896 v4).

### Experimental setup

#### Imetronic fear conditionning setup (polyfear software)

Conditioning and context tests were conducted in 40 x 35 x 30 cm chambers placed inside a sound-attenuating cubicle with a background noise of 55 dB, controlled by the SkAAProg software (Imetronic, Pessac, France). The floor consisted of stainless-steel bars allowing the delivery of electric foot shocks. During conditioning, mice received five 1-sec electric shocks (0.4 mA, ITI=1 min) after 2 minutes of habituation; the session ended 1 min after the presentation of the last shock. During the test phase (24h or 28 days after conditioning) mice were put back in the same chambers for 6 or 3 minutes, without receiving any shock.

- Imetronic fear conditionning apparatus equiped with a monochrome camera resolution: 640x360 pixels, frame rate: 24 fps, codec: avc1 (h264), bitrate: 427 kb/s

- Basler Ace1920 color camera resolution: 1920x1200 (crop using sensor ROI at 1152x852), frame rate: 50 fps, codec: mp4v, birate: 5149 bb/s, drived by pylon viewer software

#### Video sets

All videos had been recorded in our lab during fear conditioning experiments and processed with FFMPEG. (Videos from Imetronic camera were cropped at 300x280 before analysis).

#### Manual scoring

Manual scoring was performed by 2 different people in the lab using The Observer XT software (Noldus, version 15).

#### Pose estimation

The tracking file are produced using SLEAP v1.3.4 (https://github.com/talmolab/sleap/releases/tag/v1.3.4) with a RTX2080ti GPU on linux (Ubuntu)

The network was trained from 6 nodes defined on the animals body (nose, left ear, right ear, left hip, right hip and tail root) on 500 frames.

A model was created from each experimental condition. These models and training set of images are freely available on thehuggingface site: https://huggingface.co/datasets/gillescourtand

#### Statistical analysis

For all statistical analyses, freezing duration values per animal were grouped as 1 minute bins.

Bout-level confusion matrix: A confusion matrix is typically used for classification tasks where discrete classes exist (e.g., “freezing” vs. “not freezing”) and predictions and ground truth are aligned at the same temporal or instance level (e.g., per frame, per bout).

We consider bouts as unit (not frames) and we have treated each bout as a binary event (detected or not). This ignores temporal precision but quantifies detection accuracy. At the event level, one manual bout split into several automatic bouts still counts as one match : bouts closer than a gap (0,5s) are merged into one. Temporal tolerance define a “match” if software-detected bouts overlap with manual bouts within a tolerance (±250 ms). This relaxes strict frame-level alignment. (only to decide whether a manual and an automatic bout touch. It absorbs reaction-time and perception lag.)

- **TP**: Bouts detected by both manual and software within ±X seconds.

- **FP**: Software bouts with no manual counterpart within ±X seconds.

- **FN**: Manual bouts with no software counterpart within ±X seconds.

We quantified systematic bias (mean signed difference, software minus reference), mean absolute error (MAE), and agreement was quantified using Bland–Altman^26^ analysis and intraclass correlation coefficients (ICC(A,1); two-way mixed-effects model, absolute agreement, single measures^28^) enabling characterization of both systematic measurement bias and overall reliability for each automated method relative to the mean of the two human scorers, which served as the reference standard.

Friedman test (Non-parametric Friedman test was used due to non-normal distribution of freezing durations); Bland Altman (Bland-Altman analysis assessed agreement by plotting differences against means, with 95% limits of agreement), ICC(A,1) (intraclass correlation coefficient, two-way mixed-effects model, absolute agreement), were performed. Correlation analysis quantified the strength of association between hand-scored freezes and the computer measures with different software. All statistical analyses were performed using Prism (GraphPad) and custom python code using scipy.stats and pingouin libraries. (figures: matplotlib, seaborn, Inkscape)

### Software Pipeline and Functionalities

#### Video Pipeline (Pixel analysis)

In the video analysis interface (Figure 1B), input files are loaded by dragging and dropping a batch of video files onto the panel, or by selecting the containing folder via the load button. Freezing-Point currently supports all formats compatible with the OpenCV library^29^ (.avi, .mp4, .mkv and more). All loaded videos are listed in the pixel analysis panel. Individual videos can be previewed by selecting the corresponding entry in the list, and a frame-by-frame player is available for visual inspection.

Analysis parameters are displayed below the file list and can be adjusted from their default values when necessary. Default parameters were experimentally optimized to enable reliable analysis across a wide range of recording conditions; all results presented in this study were obtained using default settings. A common source of artifact in video analysis is motion originating outside the target animal, including activity beyond the experimental area, reflections, or embedded timestamps. To minimize such interference, a region-of-interest (ROI) cropping function restricts analysis to a user-defined sub-region of the frame, selectable via an interactive rectangle overlay on the video preview. Digital noise related to sensor quality, which is often pronounced under short-exposure conditions, is managed by an adjustable background noise level parameter that can be previewed interactively, and by an optional median filter whose strength is selectable across four levels (“Gentle” to “Heavy”). These settings can be modified by experienced users or left at their default values for standard analyses. Prior to analysis, the software automatically checks frame rate and duration for each video and flags files that deviate from the set-level values with a status indicator; a tooltip provides a description of the detected inconsistency. Files identified as problematic can be removed before the analysis is launched.

Regarding the use of material resources for computing, we have optimized data processing to make it fast while adapting it to the resources of the machine being used. We use multiprocessing by recruiting processors based on their availability. Freezing-Point can operate a batch of 10 videos (1152x852 pixel) of 6 minutes at a recording framerate of 50 frames per second in less than 5,5 minutes (i.e. 500 frames per second) using fairly recent currently used computer (core i7 10^th^ gen). The analysis time drops to 20 seconds for the same number of 300×260 pixel videos of 6 minutes at 25fps. Finally, to enhance compatibility with different types of hardware, especially old or low-powered computers, we implemented an approach that supports sequential “chunk” computation to reduce RAM usage.

The principle of analysis (image processing, automatic threshold calculation) will be detailed in the Material and method section.

#### Track pipeline (track analysis)

This involves performing the analysis based on data generated by pose estimation software. From the first window (Figure 1A) via the track analysis interface by dragging and dropping a batch of track files or by selecting the containing folder. Input files consist of time-series coordinates representing the positions of labeled anatomical landmarks, as defined during the image-labelling stage prior to network training. Freezing-Point currently supports .csv files exported from DeepLabCut and SLEAP; support for .h5 files is planned for a future release.

Before launching the analysis, several preliminary configuration steps are required. Selecting a file displays a “nodes map” in the preview area: a schematic representation of the mouse with six labeled keypoints overlaid (nose, left ear, right ear, left hip, right hip, tail root). All calculations are performed from these six nodes, which currently constitute the fixed set required by the software. A correspondence between the keypoint labels in the tracking file and the generic node labels defined in Freezing-Point is then established via a point-and-select interface in the GUI.

Frame rate must also be confirmed at this stage, as it cannot be automatically inferred from .csv files (default: 25 fps), and the minimum freezing sequence duration is specified before launching the analysis.

#### Result files

This first step produces a set of result files gather in one folder. For each video a csv file containing frame numbers, a column containing the animal’s activity level measured for the considered frame (pixel count of the frame difference), a boolean to describe “raw-freezing” (freezing value before post-processing), a boolean for measured freezing (freezing value taken in account for final calculation), warning if raw-value and post-processed value are differents, standard deviation based on activity values and length for each identified freezing sequence.

A summary file (csv) compiles the measurements from all videos with a reminder of the analysis parameters used (minimal freezing duration, activity threshold, video framerate) and a presentation in percentages and by 1-minute bin of freezing time.

A json file (freezing_template.json) contain all the analysis informations and can be used to initialize the parameters for a new analysis or to display result file in the correct conditions.

A summary json file contain the complete analysis

### Algorithm overview

#### pixel-based analysis

The pixel analysis pipeline comprises five major stages, as shown in Figure 4: first, process each frame applying pre-processing (noise filtering, convert to grey level) and calculate activity from successive frames subtraction (The frame contains the actual image that was read from the video file, it’s returned as an array holding the pixel values that represent the image). Second, from activity values calculates optimal threshold below that we detect freezing. Third detect and identify “freezing frames” applying the threshold. Fourth we post process this “raw freezing” to remove false positive or negative. Filth we propose a visualization window to check and adjust the results.

Animal activity measurement is the result of a pixel difference on a frame-by-frame basis. Recorded video files are first passed into a pre-processing stage. During pre-processing, sensor noise, evident as granular specks caused by isolated bright pixels (so called “salt and pepper” noise) is corrected by applying a median filter. This filter takes the median of all the pixels under the kernel area and the central element is replaced with this median value. The size of the kernel is experimentally define depending the size of the sensor. The user can adjust the filter strength by choosing from 4 levels: gentle, moderate, strong, heavy. For each level, the filter is applied according to the image size, with limit values based on multiple of a minimal 320*240 pixels sensor (by default for sensors inferior to 1280*960 we don’t apply any filter, the weight of each pixel in term of motion information is too high and applying a smoothing filter can artificially reduce the amount of motion in the video). Next, color images (RGB) are converted to grey scale following the CIE description (Y601=0,299R +0,587G+0,114B) to simplify and speed up processing. To detect motion, we subtract successive frames and count the pixels whose value has changed, but depending on the quality of the sensor, there may be a difference in pixel intensity in a region where there is no motion due to another type of sensor noise: the inter-frame grey level variation. To overcome this problem, we propose a preview window in which the user can interactively define the grayscale range to be considered as motion for pixel analysis. By default, we experimentally consider a value of 18 to be suitable for most videos but the user can adjust this setting visually using the player integrated into the interface by activating the ‘background level’ function, which highlights in blue the pixels used for motion detection overlaid on the video. So the pre-processed frames are subtracted to calculate the amount of “moving” pixels, this is the most widely used method for this type of analysis, this measurement is defined as “activity” in the result table.

#### Freezing threshold calculation

This step consists of define if the animal is moving or not in consecutive frames of a video sequence. To do this we use the measured “activity”. Detection algorithms include different steps: freezing threshold calculation, freezing frame identification, post processing for freezing sequence extraction.

To define this threshold automatically we developed a custom algorithm inspired by both greedy optimization and the watershed transform commonly used in image segmentation^30^.

The adaptive threshold algorithm treats the activity time series as a 1D topographic surface, where local minima (low activity) are recursively expanded into plateaus representing candidate freezing bouts. Growth is constrained by an adaptive bound derived from the variance of the initial segment, preventing absorption of low-amplitude motion. The final threshold is set to the median of all plateau levels across the session, ensuring robustness to noise and inter-individual variability

At this stage we define the freezing threshold for each video. To define the threshold that will be used, we calculate the median value of all the thresholds calculated. This threshold will define the level of activity below which we consider the animal to be freezing. It is therefore important for an accurate evaluation of the freezing threshold that all the videos concerning all the animals (control and test) are mixed so as not to define a too high threshold.

We obtain “raw-freezing” values which need to be post-processed to be accurate. These results contains outliers, false moving due to light flickering or compression artifact, or false freezing too short to be freezing or just a slow movement. In a first step a closing operation is applied to fill holes in raw freezing sequences. The size of the window for this operation is a crucial factor that affects the quality of the results. A small window will not effectively eliminate noise-induced interruptions, while a large window will excessively merge sequences incorporating the actual movements of the animals. We consider as the window size, the shortest sequence that a human scorer takes into account for freezing: 200ms. Then a moving median filter is applied to eliminate isolated freezing frames. A supplementary step allows the confidence level of each sequence to be checked by comparing the difference in frame numbers between raw freezing and the selected freezing. For this purpose, we use the ratio: 1-(measured freezing – raw-freezing) / raw-freezing

If this value is below 0.5, the sequence is considered unacceptable and is replaced by the raw-freezing values to which a minimal size of 3 frames closure operation is applied. Finally we filter the sequences by duration depending the settings of the user (“minimal freezing duration”).

#### Check and refine analysis

The last step of the pipeline is the interactive part. The user can interact with the results to visually refine the detection. Some freezing sequences may be inaccurate due to a threshold that is too restrictive or too permissive, influenced by noise in the signal (sensor’s noise, compression artifacts, even particular animal behavior…). The user can then recalculate the threshold based on sequences that they have visually identified and marked using markers placed on the timeline. The result of applying this new threshold can be previewed directly in the display area, overlaid on the previous result. It is also possible to load a manual scoring file to compare it with the software’s results. To do this, the user can compare the video to the detected freezing sequences plotted on the graph, but also activity curve and “raw” unmodified freezing detection. This new threshold can be applied to redefine the entire batch of files.

This process is iterative and can be repeated multiple times until a satisfactory result is reached. Then the summary result file is updated.

Finally, summary results files are created, a summary table with measurements for each animal (duration, number of sequences, bin per min....) and a .json file containing all the parameter of the analysis session which can be used as a template for further analysis of the same experimental conditions.

We then developed interactive visualizations function for both results and original data with aim to help users to intuitively understand and visually inspect the effect of each parameter, which we hope will facilitate more usability, transparency, and reliability in the analysis.

#### Track pipeline (track analysis)

The data produced by tracking software suffers from noise and artifact problems, which are inherent to all tracking systems and how they manage light variation, sensor noise, lack of resolution, motion blur, compression artifact, even deep learning ones, and critically affect results. Even a simple measure such as total distance traveled by the animal is highly susceptible to these problems, but they have a particularly devastating effect on the derivation of velocities, accelerations and sequences of immobility. Correction of the raw data is necessary for accurate analysis. In most cases, the solution adopted is to smooth the data to obtain a regular trajectory, a correct calculation of speeds when the animal is moving, and isolation of immobility sequences during freezing. As has been shown^31^, the sometimes erratic nature of animal movements requires the correct application of appropriate smoothing methods. Moreover, methods that are appropriate when the animal is moving become inappropriate when it stops. For example, Savitzky-Golay^32^ smoothing often used to smooth tracking values but known it may not work well when the data has sudden changes or anomalies. We chose to apply only a small median filter (3 frames size, this technique is widely used in signal processing and image processing because it is very effective in removing noise while preserving the original signal) before correcting on a case-by-case basis the points that deviate from the consistency criteria we have defined from the animal’s anatomical data. We’ll apply post-processing to the final detected freezing sequences.

1- missing points are corrected by linear interpolation (interpolate function of pandas)

2- A moving median filter of size 3 is apply on the data

3- looking for outliers nodes positions (based on morphological characteristics of the mouse body)

- calculate mean distance variation between two nodes and its standard deviation
- define distance variation threshold : threshold=meanVar + 5x stdVar
- detect isolated peaks (height of the peaks should be at least 10 times higher than neighboring values, width should be around 1 or 2 units)
- correct position of the node which has the largest displacement by interpolation

4- recalculate distance-variation parameters

5- looking for outliers nodes positions in windows size 5 and correction by interpolation

6- calculate movement and posture parameters (centroid, velocity, body ratio)

7- calculate threshold based on sum of the displacement of all node (greedy algorithm)

8- detect freezing sequences

9- freezing post-processing

## Data analysis

Analysis involves extracting information from each video to obtain the behavioral data required by the experiment. This extracted data consists of statistics related to freezing sequences count, duration and frequency but we can have access to other statistics if we use nodes tracking files as input material ( **supplementary table 2**): moving velocity, distance, animal posture, rate of explored territory or activity rate and can display the path taken by the animal and a heatmap of freezing areas (these graphs can be exported in svg vector format). Data analysis is usually a post-processing step done after all other processing tasks are completed.

Along with a player to visualize every frame in the video, the viewer also plots measured values such as velocity, displacement, body-ratio and coordinates of nodes across time.

## Author Contributions

AG and GC conceptualized, designed and implemented software’s computationnal components and graphical interface, AG designed and performed the experiments and the statistical analysis. AG and JBDS performed video acquisition and manual scoring, SP provided fear conditioning equipment for data acquisition. AG and GC interpreted data, prepared the figures and created illustration, BB supervised the biological part of the project and provided the financial means, GC wrote documentation and supervised the software part of the project, AG, GC and BB wrote the paper. All authors reviewed the manuscript.

## Acknowledgements

The authors thank the CIRCE platform at the INCIA Bordeaux. We are grateful to all the people who kindly provided us with videos to validate our software. AG received a PhD fellowship from GPR-MEMORY 2023, JBDS was supported by the AST NRP2024-0726 grant to S.P. and the Goliath grant to B.B.

## Availability of data and materials

Freezing-Point is released under the GNU GPL v3 license, source code, executable and a step-by-step tutorial are freely available at https://github.com/gillescourtand/Freezing-Point.

Download Freezing Point here: https://github.com/gillescourtand/Freezing-Point/releases (Current version v1.0.3).

Add-on: (Courtand, G. (2025). *Video Capture Setup for Behavioral Experiments: A practical guide for life-science researchers*. doi 10.5281/zenodo.20663041)

Programming Language: Python

The full dataset used in the current work is private. The sample videos are given only for non-commercial use and to test the Freezing-Point software. Full dataset available upon reasonable request to, pose-estimation models are available on: https://huggingface.co/datasets/gillescourtand.

