## Supplemental Table 1 for "Freezing-Point: An adaptive open-source software for automated quantification of freezing behavior"

| **Method** | **Last five years %** |
| --- | --- |
| manual/human | 23,48 |
| FreezeFrame (Actimetrics) | 25,21 |
| VideoFreeze (Med Associates) | 19,13 |
| Anymaze | 7,82 |
| Ethovision (Noldus) | 6,08 |
| Freezing (Panlab Harvard) | 3,48 |
| FreezeScan (CleverSys) | 2,60 |
| OpenSource (ScaredyRat, TimeFZ, EZTrack...) | 12,17 |

**Supplemental Table 1:** Proportion of methods used to measure freezing in open source literature over the past five years (2020-2025), for a total of 131 publications. Search endpoint : https://www.ebi.ac.uk/europepmc/" and https://www.ncbi.nlm.nih.gov/pmc/.
