## Supplemental Table 2 for "Freezing-Point: An adaptive open-source software for automated quantification of freezing behavior"

| |
| --- |
| frame_idx |
| nodes (x,y) coordinates |
| centroid (x,y) coordinates |
| inter-nodes distance (nose-left ear, nose-right ear, left ear - right ear, tail root-left hip, tail root-right hip |
| inter-nodes variation nose_tail_dist |
| nodes and centroid displacement |
| nodes velocity |
| nodes acceleration |
| activity = nodes sum displacement |
| posture metrics: nose-tail distance, inter-ears distance, inter-hips distance |
| posture variations |
| body ratio width, height |
| plateau_label |
| sequence id, sequence length |
| activity standard deviation in sequence |
| confidence in sequence = (nodes freezing - raw freezing)/raw freezing |
| raw freezing, raw freezing dilated |
| nodes freezing |

**Supplemental Table 2:** headers in individual result file from “track” method analysis: FreezingPoint specialises in freezing analysis, but users have access to all measured data (depending on the video source or track files) and can therefore view it in the interface synchronously with the video.
