## Supplemental Table 4 for "Freezing-Point: An adaptive open-source software for automated quantification of freezing behavior"

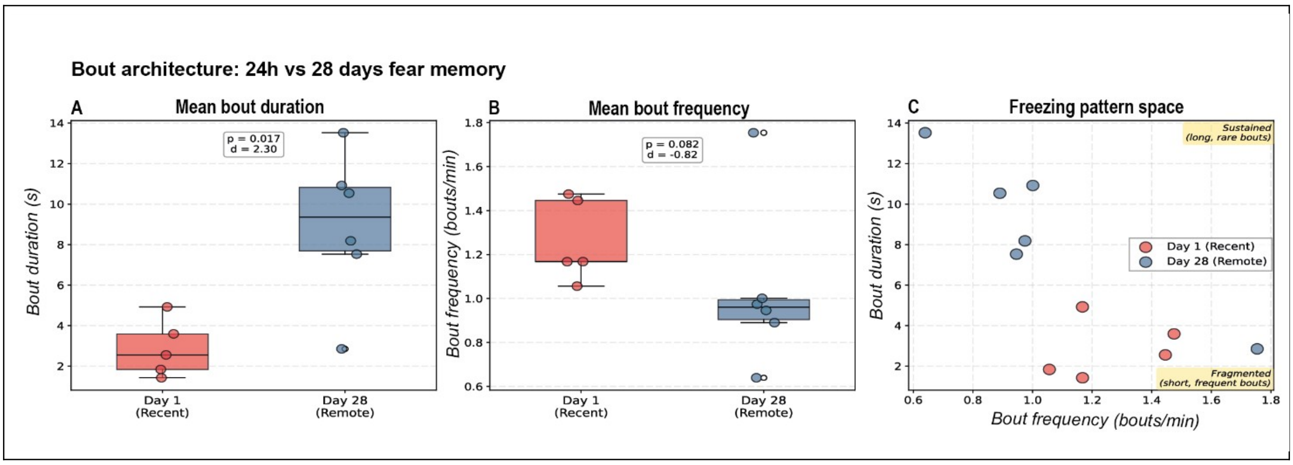


**Supplemental figure 4: Bout architecture of freezing behavior in recent versus remote fear memory.**

**(A)** Mean freezing bout duration (s) for individual animals at Day 1 (recent memory, red) and Day 28 (remote memory, blue). Boxes represent the interquartile range, horizontal line indicates the median, and whiskers extend to the most extreme non-outlier values. Individual data points are overlaid. Day 28 animals displayed significantly longer freezing bouts than Day 1 animals (Mann-Whitney U test, $p = 0.017$, Cohen's $d = 2.30$).

**(B)** Mean freezing bout frequency (bouts/min) at Day 1 and Day 28. Despite a trend toward reduced bout frequency at Day 28, the difference did not reach statistical significance (Mann-Whitney U test, $p = 0.082$, Cohen's $d = -0.82$).

**(C)** Freezing pattern space representing the joint distribution of bout frequency and bout duration for each individual animal at Day 1 (red) and Day 28 (blue). Animals in the upper-left quadrant display a sustained freezing pattern (long, rare bouts), whereas animals in the lower-right quadrant display a fragmented pattern (short, frequent bouts). Remote memory (Day 28) is associated with a shift toward sustained freezing.
